# The activation state of EV-secreting cells determines their capacity to induce trained immunity in recipient microglia

**DOI:** 10.64898/2026.12.11.772521

**Authors:** Diana Romenskaja-Avgul, Ugnė Jonavičė, Agnė Pociūtė, Darius Widera, Augustas Pivoriūnas

## Abstract

Microglial priming induces long-lasting alterations in responses to subsequent inflammatory challenges, a key feature of trained immunity (TRIM). However, the role of extracellular vesicles (EVs) in this process remains largely unexplored. Here, we used *in vitro* model of EV-mediated microglial communication to investigate whether EVs induce TRIM in human microglia. EVs derived from unstimulated, tumour necrosis factor alpha (TNF-α) or interferon gamma (IFN-γ)-activated microglia were used to train recipient microglia for 96 h, followed by TNF-α or IFN-γ stimulation. We examined lipid raft formation, cholesterol 25-hydroxylase (CH25H) protein levels, phagocytic activity, interleukin-6 (IL-6) secretion and histone modifications. Importantly, EV training modulated the magnitude and kinetics of subsequent inflammatory responses depending on the activation state of EV-secreting microglia. EVs from unstimulated microglia delayed and prolonged functional responses, whereas EVs from cytokine-activated microglia induced faster, stronger and more sustained responses. These changes were accompanied by distinct patterns of H3K27ac and H3K4me1 enrichment at the *IL6* promoter and enhancer, suggesting a role for EV-mediated epigenetic priming in inflammatory memory.

Our findings demonstrate that EVs can induce TRIM in human microglia and suggest that, beyond direct cellular effects, EVs may modulate subsequent inflammatory responses through long-term cellular reprogramming, with implications for EV-based therapeutic strategies.

## 1. Introduction

Although the therapeutic potential of extracellular vesicles (EVs) has been demonstrated in a broad range of pathological conditions, the molecular mechanisms underlying these effects remain incompletely understood [1, 2]. EV-mediated therapeutic effects may arise from direct actions on injured cells [3, 4], modulation of the local tissue microenvironment [1, 5], immunomodulation toward a regulatory phenotype [6], or a combination of these mechanisms.

Growing evidence suggests that direct tissue repair may not be the main mechanism by which EVs exert their effects [1]. Following systemic or local administration in experimental animals, only a small proportion of EVs reaches the injury site, with limited cellular uptake, endosomal escape, and functional cargo delivery [7-11]. Thus, the substantial therapeutic benefits observed across diverse preclinical models likely involve mechanisms beyond direct tissue repair. The recently proposed extracellular modulation of cells by EVs (EMCEV) model suggests that EVs can act by modifying the extracellular environment, enabling a “one EV-to-many cells” mode of action [1]. This concept is supported by studies showing that EVs expressing 5′-nucleotidase(CD73) convert the damage-associated molecular pattern (DAMP) molecules ATP and AMP into anti-inflammatory adenosine, thereby protecting tissues from inflammatory damage [5]. Similarly, the EV membrane protein CD59 inhibits formation of the terminal complement complex C5b-9 and suppresses complement-mediated neutrophil activation [12]. EV-mediated modulation of the local microenvironment also affects resident immune cells and may therefore overlap, at least partly, with the immunoregulatory mechanisms discussed below.

Mounting evidence from diverse *in vivo* experimental models indicates that the therapeutic effects of EVs are mediated primarily through immune system reprogramming [6]. Mesenchymal stromal cell (MSC) EVs promoted neuroprotection following ischemic stroke by modulating polymorphonuclear neutrophils (PMNs) [13]. Notably, PMN depletion recapitulated the effects of MSC-EVs on neurological recovery and ischemic injury, suggesting that MSC-EVs may reprogram PMNs to limit their infiltration into the post-stroke brain [13]. Macrophages educated with EVs derived from lipopolysaccharide (LPS)-primed MSCs improved survival following lethal acute radiation in mice by promoting hematopoietic recovery [14]. Similarly, adoptive transfer of murine alveolar macrophages pretreated with MSC-derived EVs reduced inflammation and lung injury in LPS-challenged mice [15]. These and other studies demonstrate that EVs can act as potent immunomodulators of different types of innate and adaptive immune cells, shifting pro-inflammatory immune responses toward a regulatory phenotype [6].

Trained immunity (TRIM) refers to long-term functional reprogramming induced by endogenous or exogenous stimuli, resulting in enhanced or attenuated (tolerant) responses to subsequent challenges after cells return to a resting state [16, 17]. This adaptive reprogramming enables cellular responses to be dynamically shaped by temporal and environmental cues [17-21].

Recent findings revealed the importance of TRIM mechanisms during the development and progression of various neurological disorders [22]. Pro-inflammatory stimuli or cortical microinfarcts can induce a TRIM response in brain-resident immune cells such as microglia or border-associated macrophages [22-24].

Interestingly, peripheral myeloid cells, including bone marrow-resident hematopoietic stem and progenitor cells (HSPCs), can also be reprogrammed toward TRIM in response to brain pathologies such as ischemic stroke [25] and traumatic brain injury [26]. Strikingly, stroke-induced TRIM reprogramming of HSPCs and their monocytic progeny contributes to inflammatory cardiac dysfunction [25]. Together, these findings highlight TRIM as a potentially universal pathogenetic mechanism and a promising therapeutic target.

However, the role of EVs in inducing or modulating TRIM across different cell types remains largely unexplored. It has been proposed that EVs carrying the HIV-1 protein Nef may contribute to the induction of TRIM in human monocytes by reprogramming lipid metabolism [27]. These reprogrammed cells then may cause chronic inflammation and HIV-associated comorbidities [27]. Another report showed that MSC-EVs mitigated the LPS-induced TRIM response in mice [28]. Thus, it remained unclear whether EVs can act as potent inducers of TRIM and, if so, whether EV-induced TRIM is determined by the activation state of the EV-producing cells. To address these questions, we investigated the effects of EVs derived from unstimulated and tumour necrosis factor alpha (TNF-α)- or interferon gamma (IFN-γ)-stimulated human microglia on the TRIM response in recipient microglial cells.

Our results demonstrate that EVs induce long-term reprogramming of lipid raft formation, phagocytic activity and interleukin-6 (IL-6) secretion in human microglia, thereby altering their responses to subsequent TNF-α or IFN-γ stimulation. These functional changes are accompanied by alterations in cholesterol 25-hydroxylase (CH25H) protein levels and epigenetic modifications of the *IL-6* promoter and enhancer. Importantly, EVs derived from unstimulated, TNF-α-, or IFN-γ-stimulated microglia induced distinct TRIM responses in recipient cells.

In conclusion, we demonstrate that EVs induce TRIM in human microglia, with the response determined by the activation state of the EV-secreting cells.

## 2. Materials and methods

### 2.1. Immortalised human microglia cell culture

The immortalised human microglial cell line (HMG) (Cat. No. T0251), generated by lentiviral transduction with the SV40 Large T antigen, was obtained from Applied Biological Materials Inc. (abm, Richmond, BC, Canada). Cell culture was maintained as previously described [29]. Briefly, cells were cultured in rat tail collagen I-coated tissue culture flasks (50 μg/mL; Gibco, Thermo Fisher Scientific) in high-glucose Dulbecco’s Modified Eagle Medium (DMEM; 4.5 g/L glucose; Gibco, Thermo Fisher Scientific) supplemented with GlutaMAX™, 10% heat-inactivated and extracellular vesicle (EV)-depleted fetal bovine serum (FBS; Biochrom, Cat. No. A5256801, Lot. B3037917RP), and 1% penicillin–streptomycin (Gibco, Thermo Fisher Scientific; Cat. No. 15140122). Cells were maintained at 37 °C in a humidified atmosphere containing 5% CO₂.

### 2.2. Extracellular vesicle isolation and characterisation

EVs were isolated from HMG cells (passages 6–9) cultured under three experimental conditions:

i. untreated cells, hereafter referred to as EVs;
ii. cells stimulated with 20 ng/mL of recombinant human interferon-γ (IFN-γ; R&D Systems, Cat. No. 285-IF) for 72 h, hereafter referred to as EV-IFN-γ;
iii. cells stimulated with 20 ng/mL of recombinant human tumour necrosis factor-α (TNF-α; R&D Systems, Cat. No. 210-TA) for 72 h, hereafter referred to as EV-TNF-α.

Following treatment, conditioned media were collected, and EVs were isolated by differential ultracentrifugation as previously described [30]. Briefly, conditioned media were sequentially centrifuged at 300 × g for 10 min, 2000 × g for 10 min, and 20000 × g for 30 min at 4 °C to remove cells, cell debris, and large vesicles. The resulting supernatants were ultracentrifuged at 100 000 × g for 70 min at 4 ⁰C using a Sorvall LYNX 6000 ultracentrifuge equipped with a T29-8 × 50 rotor (Thermo Fisher Scientific). The EV pellets were washed once with sterile, filtered phosphate-buffered saline (PBS) and subjected to a second ultracentrifugation step at 100 000 × g for 70 min at 4 ⁰C. The final EV pellets were resuspended in sterile-filtered PBS and stored at -80 °C until further use.

Particle size distribution and concentration were assessed by nanoparticle tracking analysis (NTA) using a ZetaView® Evolution Mono instrument (Particle Metrix GmbH, Germany) with ZetaSphere software at the Life Sciences Center, Vilnius University (Vilnius, Lithuania). Prior to analysis, EV samples were diluted in sterile-filtered PBS to achieve an appropriate particle concentration for measurement. Each sample was analysed at 11 scanning positions, and the mean particle size and particle concentration were calculated using the ZetaSphere software. For yield analysis, the total particle number from each isolation was calculated by multiplying the measured particle concentration by the final suspension volume and normalised to the number of cells determined on the day of EV isolation.

EV preparations from four independent isolations were pooled and used in all subsequent experiments. Protein concentration was determined with a Pierce™ BCA Protein Assay Kit (Thermo Fisher Scientific, USA; Cat. No. 23252) according to the manufacturer’s instructions, using equal numbers of particles for all three groups. Values for all three preparations are given in Table 1.

**Table 1.** Physical and biochemical characteristics of the three microglia-derived EV preparations. Values are from pooled material of four independent isolations.

| **Parameter** | **EVs** | **EV-TNF-α** | **EV-IFN-γ** |
|---|---|---|---|
| Particles/µg | 6.02 × 10<sup>8</sup> | 1.06 × 10<sup>9</sup> | 1.13 × 10<sup>9</sup> |
| Particle concentration (particles/mL) | 1.23 × 10<sup>11</sup> | 1.64 × 10<sup>11</sup> | 1.44 × 10<sup>11</sup> |
| Modal size range (nm)<sup>a</sup> | 140-150 | 140-150 | 140-150 |
| Mean diameter (nm) | 201.8 | 202.3 | 218.4 |
| Median diameter (nm) | 179.7 | 177.7 | 192.0 |
| Protein concentration (µg/mL)<sup>b</sup> | 204.0 | 154.4 | 127.3 |

<sup>a</sup> The modal size range was defined as the 10 nm interval containing the highest number of detected particles. <sup>b</sup> Measured using equal particle numbers for all three preparations.

EV dosage was standardised in activity units (AU), with 1 AU corresponding to 3.65 × 10⁸ particles. All EV treatment experiments were performed using 1 AU.

The isolated EVs were subsequently characterised by transmission electron microscopy to assess vesicle morphology and by Western blot analysis to evaluate the expression of EV-associated protein markers (Sections 2.3 and 2.7).

### 2.3. Transmission electron microscopy

EV morphology was examined by transmission electron microscopy (TEM) at the Center for Physical Sciences and Technology (FTMC, Vilnius, Lithuania). Briefly, EV suspensions in PBS were fixed with paraformaldehyde (PFA) at a final concentration of 2% for 40 min on ice. Subsequently, Formvar-carbon-coated copper grids were placed onto 10 μL droplets of fixed EV suspensions and incubated for 20 min at room temperature to allow vesicle adsorption. The grids were then washed with PBS for 2 min and incubated with 1% glutaraldehyde for 5 min at room temperature, followed by eight washing steps with distilled water. For negative staining, the grids were incubated with UranyLess staining solution (Delta Microscopies, Mauressac, France, Cat. No. 11000) for 1 min at room temperature. Excess staining solution was carefully removed using filter paper, and the grids were air-dried for 5 min before imaging. One grid was prepared per EV sample and examined using a FEI Tecnai G2 F20 X-TWIN transmission electron microscope (FEI, The Netherlands).

### 2.4. Experimental design

The experimental design is shown in Figure 1.

**Figure 1.**
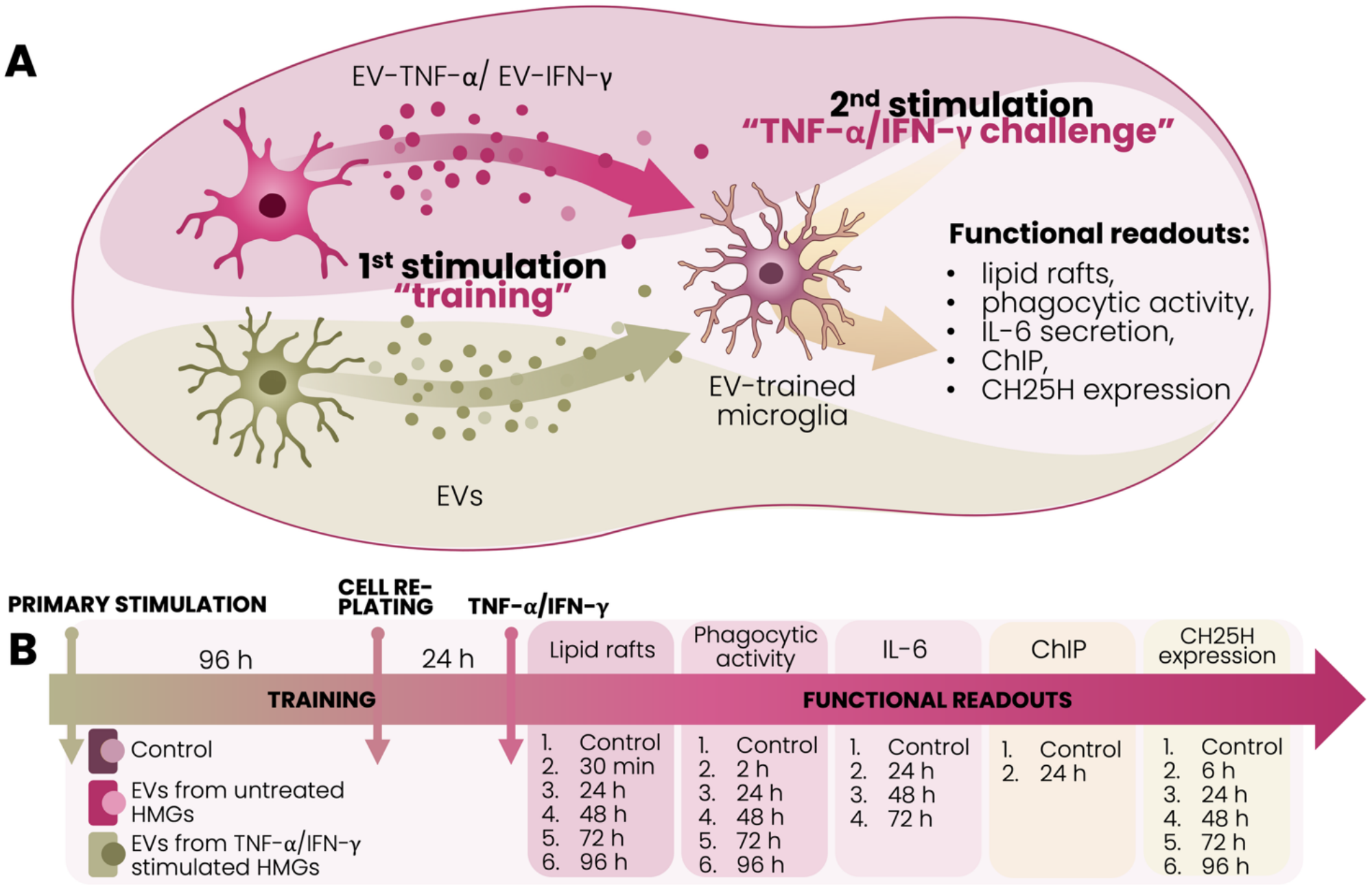
Schematic overview of the experimental design. (**A**) Conceptual illustration of the study design. (**B**) Experimental workflow. CH25H, cholesterol 25-hydroxylase; ChIP, chromatin immunoprecipitation; EVs, extracellular vesicles; EV-IFN-γ, extracellular vesicles derived from IFN-γ-activated microglia; EV-TNF-α, extracellular vesicles derived from TNF-α-activated microglia; HMGs, human microglial cells; IFN-γ, interferon gamma; IL-6, interleukin-6; TNF-α, tumour necrosis factor alpha.

We designed this study to address two main questions:

i. whether EV exposure induces long-term functional changes in microglia that modulate their responses to subsequent stimulation with pro-inflammatory factors; and
ii. whether these effects depend on the activation state of the EV-secreting microglia.

#### First stage (training)

Microglial cells were seeded in 6-well plates and either left untreated (control) or exposed for 96 h to 1 AU of EVs isolated from untreated microglia (EVs), 20 ng/mL IFN-γ-stimulated microglia (EV-IFN-γ), or 20 ng/mL TNF-α-stimulated microglia (EV-TNF-α). After 96 h, cells were replated and allowed to recover for an additional 24 h.

#### Second stage (response)

For secondary stimulation, we used either 20 ng/mL IFN-γ or 20 ng/mL TNF-α. The duration of the secondary stimulation depended on the experimental endpoint and is summarised in Figure 1.

### 2.5. Lipid raft labelling

Lipid raft labelling was performed using the Vybrant™ Alexa Fluor™ 594 Lipid Raft Labeling Kit (Thermo Fisher Scientific) according to the manufacturer’s instructions, with minor modifications, as previously described [31]. Briefly, after all treatments described in Section 2.4, cells were incubated with fluorescent cholera toxin subunit B (CT-B; 1 μg/mL) for 10 min at room temperature to label GM1 gangliosides enriched in lipid raft microdomains. After washing with PBS, CT-B was cross-linked with the anti-CT-B antibody (1:200 dilution) for 15 min at room temperature. Cells were subsequently washed with PBS, fixed with freshly prepared 4% paraformaldehyde (PFA) for 20 min at room temperature, and mounted using Duolink® PLA Mounting Medium containing DAPI (Sigma-Aldrich).

Images were acquired with a 63× oil-immersion objective. Quantification of fluorescence intensity was performed using Leica Application Suite X (LAS X) software (Leica Microsystems). Mean fluorescence intensity values from each field of view were divided by the number of cells detected (determined by counting DAPI-stained nuclei). Additionally, the GM1-positive area was quantified using Fiji (ImageJ) software by applying intensity thresholding to the GM1 fluorescence channel. The total segmented area was normalised to the number of DAPI-positive nuclei within each field of view, and expressed as GM1-positive area per cell (µm²/cell). At least three independent biological replicates were analysed, with 15 randomly selected fields of view quantified per experimental group.

### 2.6. Assessment of phagocytic activity

Following the experimental treatments described in Section 2.4, microglial cells were incubated with latex beads (2 μL/mL; L3030, Sigma-Aldrich) for 6 h. After incubation, cells were washed with PBS to remove non-internalised latex beads, fixed, and analysed using a Leica TCS SP8 confocal microscope (Leica Microsystems). Images were acquired from randomly selected fields of view, and phagocytic activity was quantified as the percentage of cells containing at least one internalised latex bead relative to the total number of cells in each field of view. Internalisation of latex beads was confirmed by confocal Z-stack imaging by assessing their three-dimensional localisation relative to cell boundaries identified in the brightfield channel and DAPI-stained nuclei. At least three independent biological replicates were analysed, with 15 randomly selected fields of view quantified per experimental group.

### 2.7. Protein isolation and Western blot analysis

Cell and EV lysates were prepared for Western blot analysis. For cell lysate preparation, cells were washed three times with PBS and lysed in Pierce™ RIPA buffer (Thermo Fisher Scientific) supplemented with 1× Halt™ Protease Inhibitor Cocktail (Thermo Fisher Scientific) for 15 min on ice. Cell lysates were collected by scraping, incubated on ice for an additional 10 min, and centrifuged at 18000 × g for 20 min at 4 °C. The resulting supernatants were collected for further analysis.

For EV lysate preparation, EV suspensions were mixed with Pierce™ RIPA buffer supplemented with 1× Halt™ Protease Inhibitor Cocktail at a 1:1 (v/v) ratio and incubated for 20 min. The resulting lysates were used for subsequent protein quantification and Western blot analysis.

Protein concentrations were determined using a Pierce™ BCA Protein Assay Kit (Thermo Fisher Scientific, USA; Cat. No. 23252) according to the manufacturer’s instructions. Following protein quantification, all samples were diluted to the lowest measured protein concentration to ensure equal protein loading for SDS-PAGE. Equal volumes of normalised protein samples were mixed with *Laemmli* sample buffer and heated at 95 °C for 5 min, separated by SDS-PAGE, and transferred onto PVDF membranes using a Trans-Blot® Turbo Transfer System (Bio-Rad).

Following electrophoresis and transfer onto PVDF membranes, membranes were blocked with 5% bovine serum albumin (BSA) in PBS containing 0.18% Tween-20 (PBS-T) for 1 h at room temperature. Membranes were then incubated overnight at 4 °C with the appropriate primary antibodies (Appendix 1). After washing with PBS-T, membranes were incubated with horseradish peroxidase (HRP)-conjugated secondary antibodies (Thermo Fisher Scientific) for 1 h at room temperature. Protein bands were visualised using Clarity™ Western ECL Substrate (Bio-Rad) and imaged using a ChemiDoc™ MP Imaging System (Bio-Rad). Densitometric analysis of CH25H protein bands was performed using Image Lab™ software (Bio-Rad). CH25H protein levels were normalised to β-actin and expressed relative to the unstimulated control in each experimental series.

### 2.8. IL-6 measurement by ELISA

Cell culture supernatants were collected following the experimental treatments described in Section 2.4 and centrifuged at 10 000 × g for 5 min to remove cellular debris. Centrifuged supernatants were stored at -20 °C until analysis. Interleukin-6 (IL-6) concentrations were determined using a Human IL-6 Sandwich ELISA Kit (Proteintech, Cat. No. KE00007 and KE00139) according to the manufacturer’s instructions. Absorbance was measured at 450 nm with a reference wavelength of 630 nm. IL-6 concentrations were calculated from a standard curve generated using recombinant human IL-6 standards provided with the kit. Prior to measurement, supernatants from the TNF-α-stimulated groups were diluted 1:1000 using the sample diluent provided with the kit, whereas samples from the IFN-γ-stimulated groups were analysed undiluted.

### 2.9. Chromatin Immunoprecipitation (ChIP) and qPCR Analysis

Microglial cell chromatin immunoprecipitation (ChIP) was performed using the Zymo-Spin ChIP Kit (Zymo Research, Irvine, CA, USA; Cat. No. D5210) according to the manufacturer’s instructions with minor modifications. Following treatment, microglial cells were fixed by adding formaldehyde solution to a final concentration of 1% and incubated for 10 min. Fixation was quenched by adding glycine solution to a final concentration of 0.125 M. After fixation, cells were processed following the commercial kit protocol. Chromatin was fragmented on ice for 4 cycles of 30 s ON and 30 s OFF at 40% amplitude using a Bandelin Sonopuls ultrasonic homogeniser (Bandelin electronic, Germany), yielding an average fragment size of 200–600 bp.

Chromatin fragments were subjected to immunoprecipitation by incubating for 24 h at 4 °C with continuous rotation using ChIP-grade rabbit anti-H3K27ac polyclonal antibody (1:1000; Abcam, #ab4729), rabbit monoclonal anti-H3K4me1 antibody (clone D1A9; 1:50; Cell Signaling Technology, #5326), or a non-specific rabbit IgG isotype control antibody (1:1000; Abcam, #ab171870). Immunoprecipitated DNA was analysed by qPCR using primers specific to genomic DNA (Appendix 2). Input DNA accounted for 4% of the total chromatin used in each immunoprecipitation reaction. The percentage of histone modification enrichment at specific genomic regions was calculated using the per cent input method according to the following formulas:

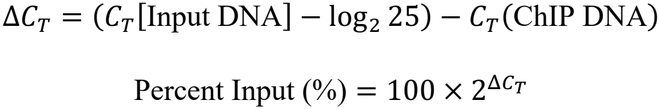

The number of biological replicates was n = 3 per group, with 3 technical replicates, using cells at passage 8 for the experiments.

### 2.10. Statistical analysis

All experiments were performed in at least three independent biological replicates. Data are presented as mean ± standard error of the mean (SEM). For imaging-based read-outs, 15 randomly selected fields of view were quantified per experimental group in each independent experiment, and the mean value per experiment was used as a single data point. Normality was assessed using Shapiro-Wilk test. Statistical differences between experimental groups were assessed using one-way analysis of variance (ANOVA) for single-time-point experiments and two-way ANOVA for time-course experiments, with Tukey’s post hoc test applied for multiple comparisons. Statistical significance was set at p < 0.05, with significance levels indicated as *p < 0.05, **p < 0.01, ***p < 0.001 and ****p < 0.0001. Exact adjusted p values are reported in the text, except for values below 0.0001, which are reported as p < 0.0001. All statistical analyses were performed using GraphPad Prism version 11.2.0 (GraphPad Software, Boston, MA, USA). Time-course data were visualised using XY plots with locally weighted scatterplot smoothing (LOWESS).

## 3. Results

### 3.1. Characterisation of microglia-derived extracellular vesicles

EVs isolated from unstimulated, TNF-α-activated and IFN-γ-activated microglia showed closely overlapping size distributions, with the same modal size range and comparable mean diameters in all three preparations (Figure 2A, Table 1). Donor-cell activation did not affect particle size but influenced production: TNF-α-activated microglia released significantly more particles per cell than both unstimulated microglia (p = 0.0038) and IFN-γ-activated microglia (p = 0.0234). No significant difference was observed between unstimulated and IFN-γ-activated microglia (p = 0.2627; Figure 2B). In addition, EV preparations from unstimulated microglia exhibited a lower particle-to-protein ratio than those from TNF-α- or IFN-γ-activated microglia, indicating a higher protein content relative to particle number (Table 1).

**Figure 2.**
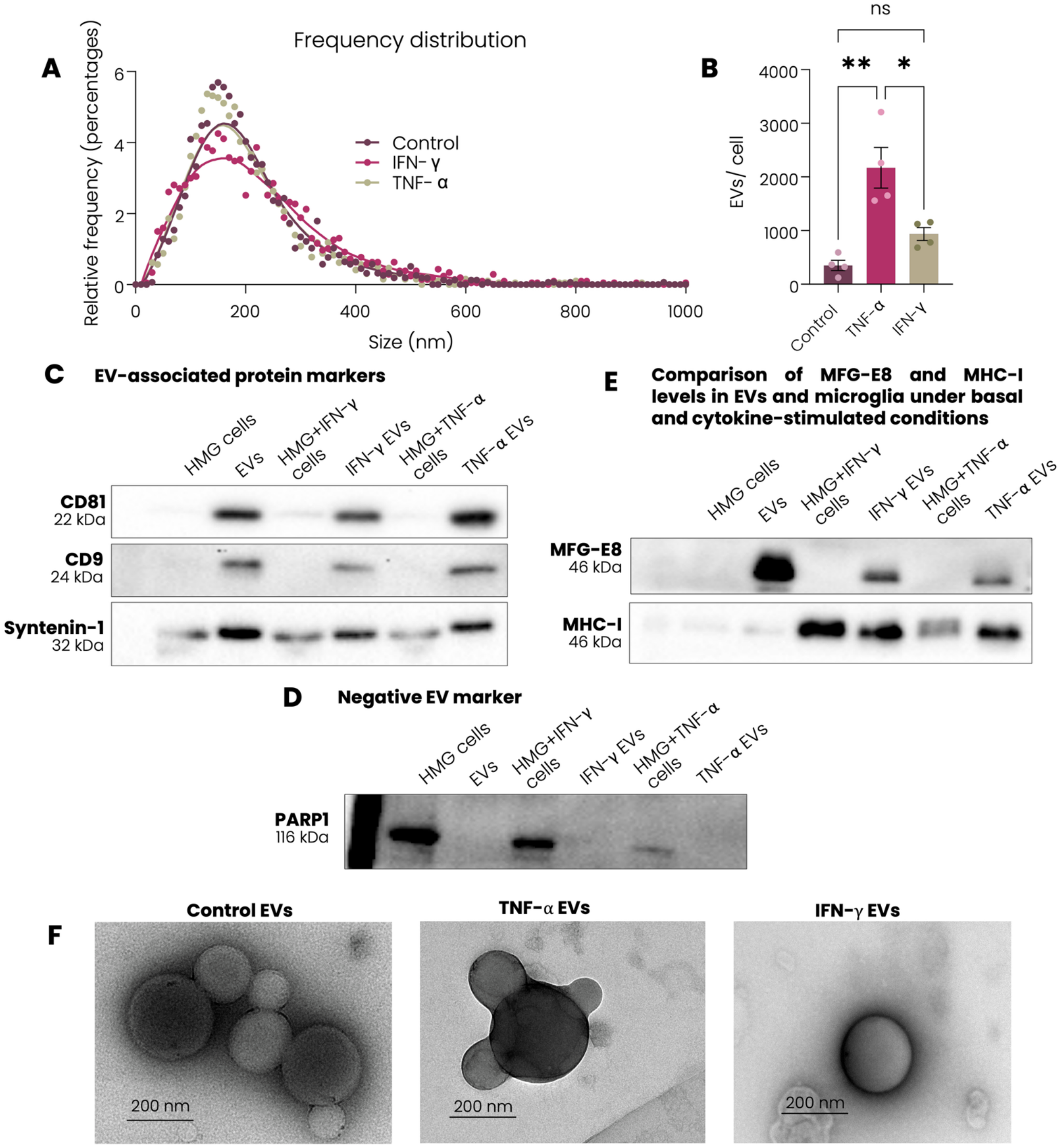
Characterisation of microglial EVs. (**A**) Particle size distributions of EV preparations determined by nanoparticle tracking analysis. Solid lines represent LOWESS-smoothed curves. (**B**) EV particle yield normalised to the final cell count determined on the day of EV isolation, shown for four independent isolations. Data are presented as mean ± SEM (n = 4); statistical significance was determined using One-way ANOVA followed by Tukey’s multiple-comparisons test. *p < 0.05, **p < 0.01. (**C**) Western blot analyses of EV-associated proteins: CD81, CD9, and syntenin-1 in EV preparations and cell lysates from unstimulated, TNF-α-stimulated, and IFN-γ-stimulated microglia. (**D**) Western blot analysis of a negative EV marker nuclear protein PARP1. (**E**) Western blot analyses of MFG-E8 and MHC-I expression in EV preparations and cell lysates from unstimulated, TNF-α-stimulated, and IFN-γ-stimulated microglia. Equal amounts of total protein were loaded for all cell lysates and EV preparations (C–E). (**F**) Representative transmission electron microscopy (TEM) images of EVs. Scale bars, 200 nm. CD, cluster of differentiation; EVs, extracellular vesicles; IFN-γ, interferon-gamma; MFG-E8, milk fat globule-EGF factor 8; MHC-I, major histocompatibility complex class I; ns, not significant; PARP1, poly(ADP-ribose) polymerase 1; SEM, standard error of the mean; TEM, transmission electron microscopy; TNF-α, tumour necrosis factor-alpha.

Western blot analyses revealed the presence of the EV-associated proteins CD9, CD81, syntenin-1 and MFG-E8 in all three EV preparations (Figure 2C, E). In contrast, the nuclear protein PARP1 was detected only in cell lysates (Figure 2D).

We also examined MHC-I expression levels in microglial cell lysates and their corresponding EV preparations to assess whether cytokine stimulation affected the abundance of this immune-related protein. Western blot analyses revealed stronger MHC-I signals in both cell lysates and EV preparations following cytokine stimulation compared with unstimulated controls (Figure 2E). These results suggest that cytokine stimulation induced an activation-associated response in microglial cells. Interestingly, unlike MHC-I, MFG-E8 expression was weaker in EV preparations from TNF-α- and IFN-γ-stimulated microglia than in those from unstimulated cells (Figure 2E).

To assess potential contamination of EV preparations with residual TNF-α, we performed an additional Western blot analysis. No detectable TNF-α signal was observed in either EV preparations or cell lysates (Appendix 3). However, potential IFN-γ carryover was not assessed; therefore, the presence of residual IFN-γ in the EV preparations cannot be excluded.

TEM analysis revealed predominantly round, membrane-bound vesicular structures of varying sizes, some of which exhibited a cup-shaped morphology (Figure 2F). These vesicle-like structures were observed both as individual particles and in clusters in all three experimental groups. Their morphology was consistent with the expected appearance of EVs.

### 3.2. EVs induce long-term reprogramming of lipid raft formation in human microglia

We used a simplified *in vitro* model of EV-mediated microglial communication to investigate whether EV exposure induces long-term functional reprogramming of lipid raft formation in human microglia by modulating responses to subsequent stimulation with TNF-α and IFN-γ.

We first characterised the time course of TNF-α-induced lipid raft formation to establish an appropriate experimental window for assessing the long-term effects of EV exposure. Treatment with 20 ng/mL TNF-α induced a time-dependent increase in lipid raft formation, reaching a peak at 24 h and declining to the basal level by 96 h (Figure 3A-C). Based on these findings, we selected a 96 h EV training (pre-treatment) period to allow lipid raft organisation to return to baseline before secondary stimulation. Microglial cells were pre-treated with 1 AU of either control EVs or EV-TNF-α for 96 h, followed by secondary stimulation with 20 ng/mL TNF-α. Lipid raft formation was subsequently assessed after 30 min, 24, 48, 72, and 96 h.

**Figure 3.**
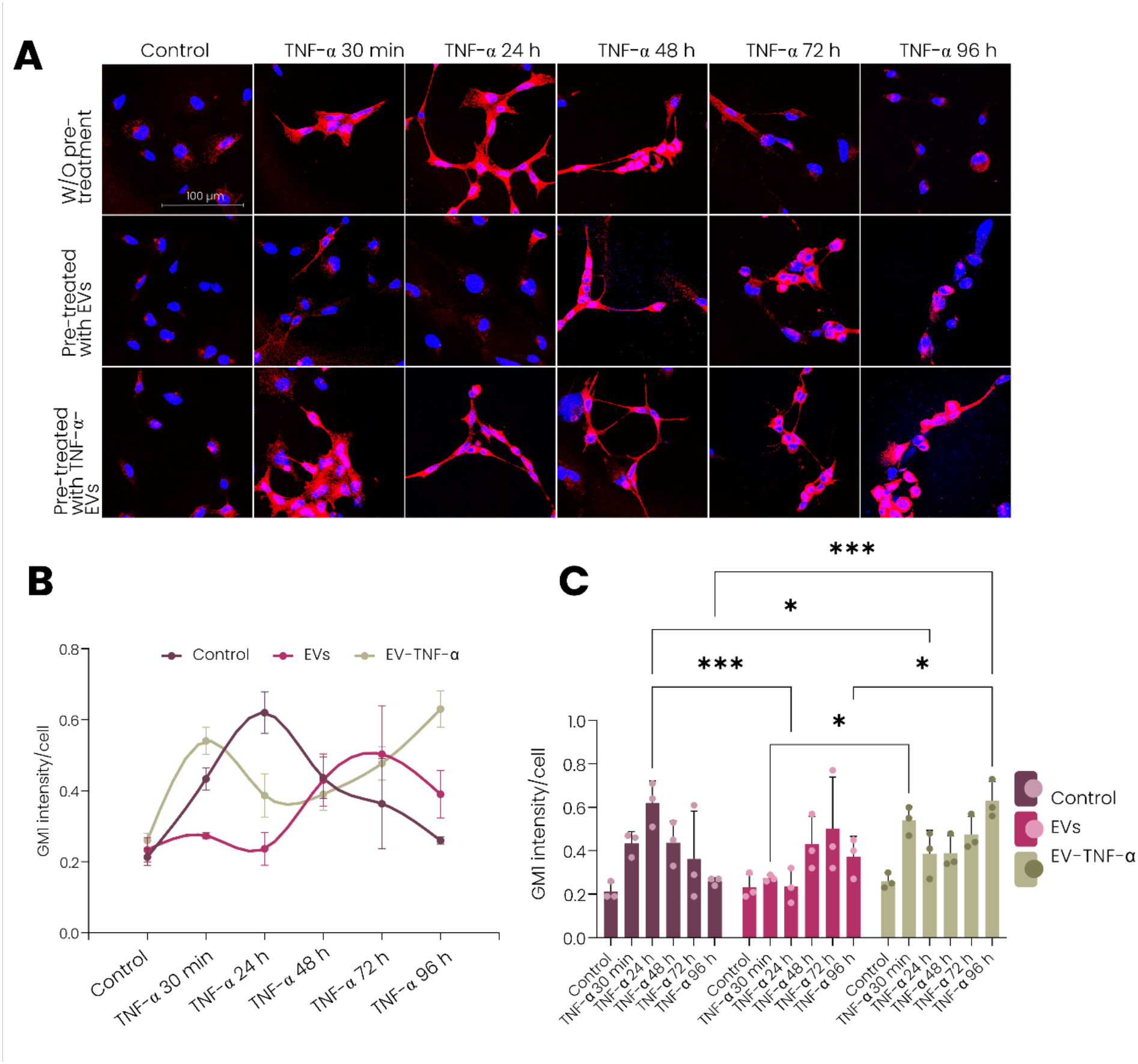
EVs induce long-term reprogramming of TNF-α-induced lipid raft formation in human microglia. (**A**) Representative confocal microscopy images of lipid raft staining in human microglial cells following TNF-α stimulation without EV pre-treatment (W/O pre-treatment) or after pre-treatment with EVs derived from unstimulated microglia (EVs) or TNF-α-activated microglia (EV-TNF-α). Cells were pre-treated with 1 AU of EVs for 96 h and subsequently stimulated with 20 ng/mL TNF-α for the indicated durations. Lipid rafts (GM1) are shown in red and nuclei in blue. Scale bar: 100 µm. (**B**) Dynamics of lipid raft formation following TNF-α stimulation in cells without pre-treatment and in EVs- and EV-TNF-α-pre-treated cells. Solid lines represent LOWESS-smoothed curves. (**C**) Quantification of GM1 fluorescence intensity per cell at the indicated time points. Data are presented as mean ± SEM from three independent biological experiments (n = 3). Statistical significance was determined using two-way ANOVA followed by Tukey’s multiple-comparisons test. *p < 0.05, ***p < 0.001. EVs, extracellular vesicles; EV-TNF-α, extracellular vesicles derived from TNF-α-activated microglial cells; GM1, monosialotetrahexosylganglioside; SEM, standard error of the mean; TNF-α, tumour necrosis factor alpha.

Our results demonstrate that EV pre-treatment markedly altered the kinetics of lipid raft formation following secondary stimulation, with effects dependent on the activation state of the EV-secreting microglia. Compared with control cells receiving no EV pre-treatment, EV-pre-treated cells exhibited a more gradual response, reaching maximal lipid raft formation at 48-72 h before returning to baseline by 96 h. In contrast, EV-TNF-α pre-treatment induced a pronounced early response, with GM1 fluorescence intensity at 30 min being 24.6% higher than in control cells and 97.6% higher than in EV-pre-treated cells (p = 0.0107) (Figure 3A,B). Notably, this enhanced response persisted for up to 96 h, when GM1 fluorescence intensity remained 142.3% and 68.8% higher than in control and EV-pre-treated cells, respectively (p = 0.0004 and p = 0.0144, respectively) (Figure 3C).

Additional quantification of the GM1-positive area per cell revealed similar trends to those observed for GM1 fluorescence intensity (Appendix 4 A, B). At 96 h, EV-TNF-α-pre-treated microglia exhibited 308.1% and 135.7% greater GM1-positive area per cell than control cells and EV-pre-treated cells, respectively (p = 0.0167 and p = 0.0341, respectively).

We next used the same experimental approach to investigate the effects of IFN-γ. Microglial cells were pre-treated with 1 AU of either control EVs or EV-IFN-γ and subsequently challenged with 20 ng/mL IFN-γ (Figure 4A-C). In control cells without EV pre-treatment, IFN-γ induced a transient increase in lipid raft formation, which peaked at 24-48 h and declined towards baseline by 72-96 h. In contrast, pre-treatment with EVs from unstimulated microglia resulted in a more sustained response, with GM1 fluorescence intensity remaining elevated at 96 h (383.3% higher than in cells without EV pre-treatment; p = 0.0005). EV-IFN-γ pre-treatment further enhanced this response at later time points, with GM1 fluorescence intensity reaching its highest level at 96 h, when it was 491.1% higher than in cells without EV pre-treatment (p < 0.0001) and 22.3% higher than in control EV-pre-treated cells.

**Figure 4.**
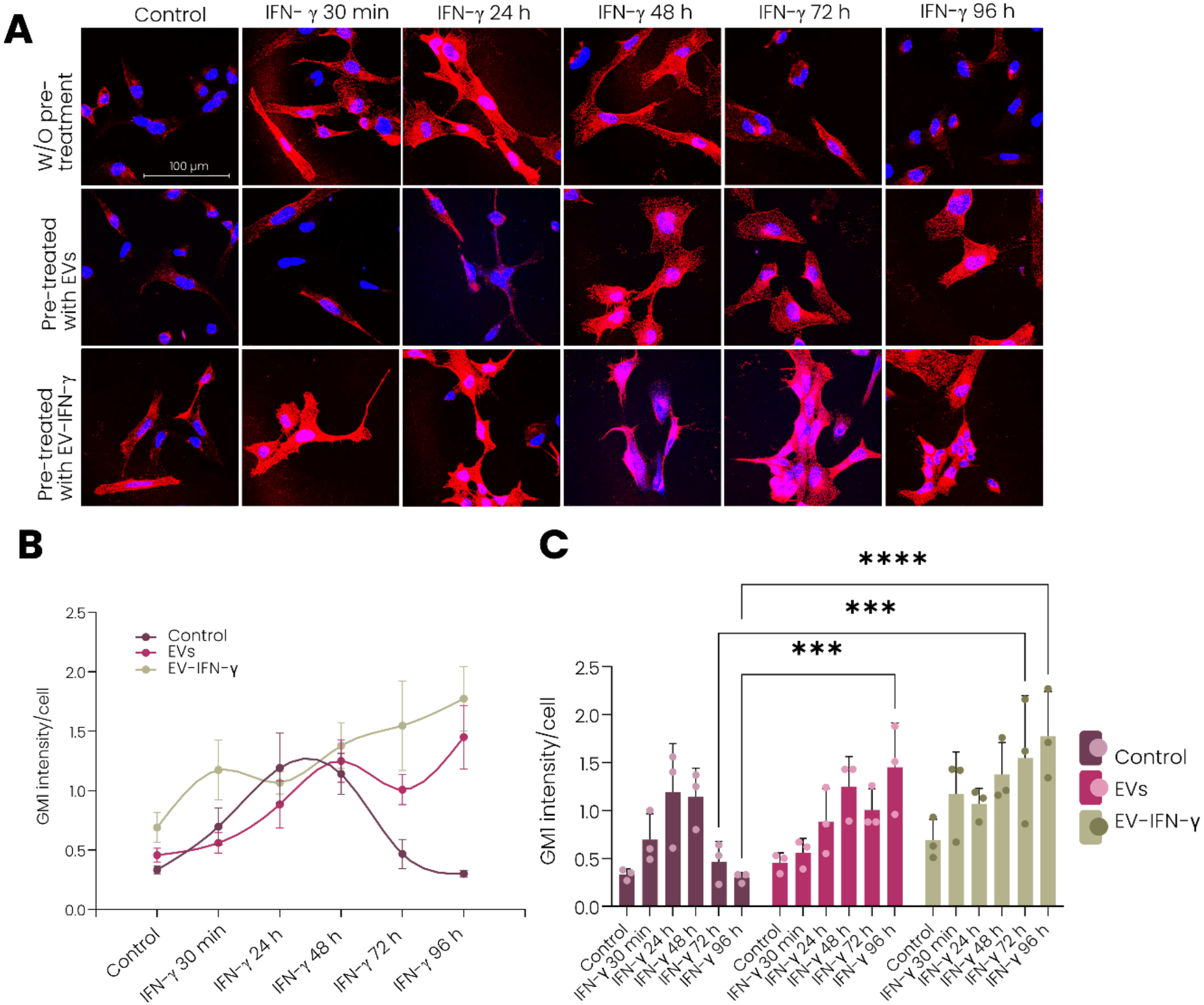
EVs induce long-term reprogramming of IFN-γ-induced lipid raft formation in human microglia. (**A**) Representative confocal microscopy images of lipid raft staining in human microglial cells following IFN-γ stimulation without EV pre-treatment (W/O pre-treatment) or after pre-treatment with EVs derived from unstimulated microglia (EVs) or IFN-γ-activated microglia (EV-IFN-γ). Cells were pre-treated with 1 AU of EVs for 96 h and subsequently stimulated with 20 ng/mL IFN-γ for the indicated durations. Lipid rafts (GM1) are shown in red and nuclei in blue. Scale bar, 100 µm. (**B**) Dynamics of lipid raft formation following IFN-γ stimulation in cells without pre-treatment and in EVs- and EV-IFN-γ-pre-treated cells. Solid lines represent LOWESS-smoothed curves. (**C**) Quantification of GM1 fluorescence intensity per cell at the indicated time points. Data are presented as mean ± SEM from three independent biological experiments (n = 3). Statistical significance was determined using two-way ANOVA followed by Tukey’s multiple-comparisons test. ***p < 0.001, ****p < 0.0001. EVs, extracellular vesicles; EV-IFN-γ, extracellular vesicles derived from IFN-γ-activated microglial cells; GM1, monosialotetrahexosylganglioside; IFN-γ, interferon gamma; SEM, standard error of the mean.

Notably, in contrast to EV-TNF-α-pre-treated microglia, cells pre-treated with EV-IFN-γ exhibited approximately twofold higher basal GM1 fluorescence intensity than cells without EV pre-treatment, even before secondary IFN-γ stimulation (Figure 4C, control bars).

Quantification of the GM1-positive area per cell further supported these observations, with EV-IFN-γ-pre-treated microglia exhibiting 1431.8% (15-fold) and 288.6 % greater GM1-positive area per cell at 96 h compared with control cells (p = 0.0008) and EV-pre-treated cells (p = 0.0029), respectively (Appendix 4 C, D).

Our results demonstrate that EVs induce long-term changes in the regulation of lipid raft formation, which is strongly influenced by the activation state of the EV-secreting microglia.

### 3.3. EV training modulates the expression of cholesterol 25-hydroxylase (CH25H) in microglia

Given the central role of cholesterol in lipid raft organisation, we next investigated whether EV training modulates expression of microglial CH25H protein in response to subsequent stimulation with TNF-α or IFN-γ. In control microglia without EV pre-treatment, CH25H protein levels remained relatively stable during the initial 48 h after TNF-α stimulation, followed by a gradual decline towards the end of the observation period (Figure 5 A-C). A similar pattern was observed in cells pre-treated with EVs from unstimulated microglia. In contrast, EV-TNF-α pre-treatment resulted in a progressive increase in CH25H protein expression following secondary TNF-α stimulation, reaching a maximum at 72 h and remaining elevated at 96 h. At 72 h, CH25H protein levels in EV-TNF-α-pre-treated cells were 375.4% higher than in control cells without EV pre-treatment (p = 0.0147) and 351.2% higher than in EV-pre-treated cells (p = 0.0165). This difference persisted at 96 h, with CH25H protein levels remaining 333.3% (p = 0.0331) and 601.8% (p = 0.0155) higher than in the respective groups.

**Figure 5.**
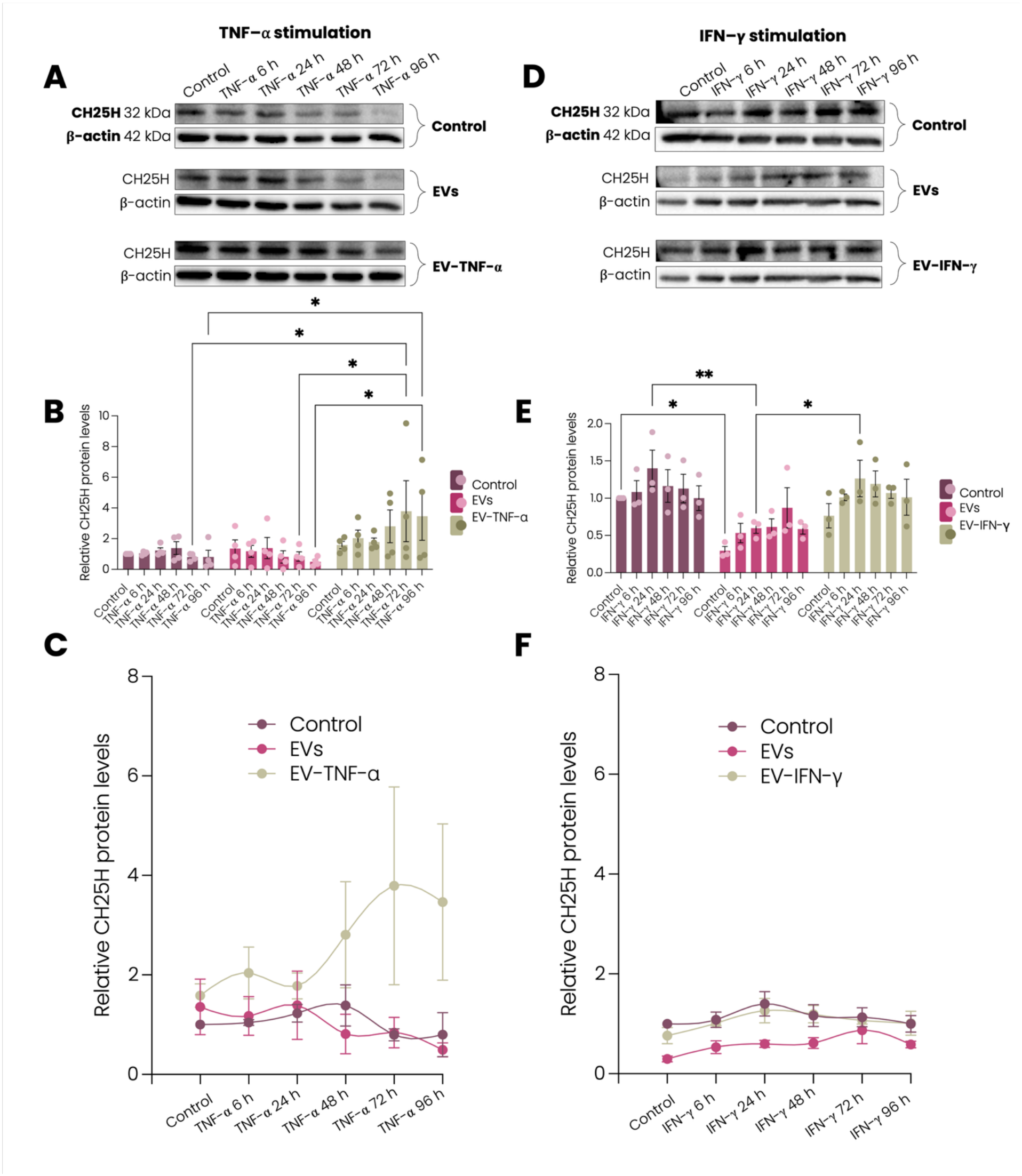
Effects of microglia-derived EV pre-treatment on CH25H protein expression following secondary TNF-α or IFN-γ stimulation. (**A, D**) Representative Western blots showing CH25H and β-actin protein levels following TNF-α (**A**) or IFN-γ (**D**) stimulation in control cells without EV pre-treatment and in cells pre-treated with the respective EV preparations. (**B, E**) Densitometric quantification of CH25H protein levels at the indicated time points following TNF-α (**B**) or IFN-γ (**E**) stimulation. CH25H protein levels were normalised to β-actin and expressed relative to non-pre-treated, unstimulated control cells. (**C, F**) Dynamics of CH25H protein expression following TNF-α (**C**) or IFN-γ (**F**) stimulation. Solid lines represent LOWESS-smoothed curves. Data are presented as mean ± SEM (n = 3 – 4 independent biological experiments). Statistical significance was determined using two-way ANOVA followed by Tukey’s multiple-comparisons test. *p < 0.05, **p < 0.01. CH25H, cholesterol 25-hydroxylase; EVs, extracellular vesicles; EV-TNF-α, extracellular vesicles derived from TNF-α-activated microglial cells; EV-IFN-γ, extracellular vesicles derived from IFN-γ-activated microglial cells; IFN-γ, interferon gamma; SEM, standard error of the mean; TNF-α, tumour necrosis factor alpha.

We next examined the effects of EV training on CH25H protein expression following IFN-γ stimulation (Figure 5 D-F). In control cells without EV pre-treatment, CH25H protein levels increased following IFN-γ stimulation, peaking at 24 h before gradually returning towards baseline by 96 h. A similar temporal pattern was observed in EV-IFN-γ-pre-treated cells. In contrast, cells pre-treated with EVs from unstimulated microglia exhibited lower CH25H protein levels throughout the observation period, with a delayed maximum at 72 h. Notably, even before secondary IFN-γ stimulation, CH25H protein levels in EV-pre-treated cells were 71% lower than in control cells without EV pre-treatment (p = 0.0128). At 24 h, CH25H protein levels in EV-pre-treated cells remained 57.9% lower than in control cells (p = 0.0043) and 53.3% lower than in EV-IFN-γ-pre-treated cells (p = 0.0193).

These findings demonstrate that EV training modulates microglial CH25H expression following subsequent TNF-α or IFN-γ stimulation, with the response depending strongly on the activation state of the EV-secreting cells.

### 3.4. EVs induce long-term reprogramming of phagocytic response in human microglia

We next investigated whether EV training modulates microglial phagocytic responses to subsequent stimulation with TNF-α or IFN-γ. TNF-α induced a rapid increase in phagocytic activity in control microglia, peaking at 24-48 h before declining towards baseline by 72-96 h (Figure 6 A,B). EV pre-treatment delayed this response, which peaked at 72 h, whereas EV-TNF-α pre-treatment induced a rapid increase within 2 h that remained elevated throughout the 96 h observation period. At 2 h, phagocytic activity in EV-pre-treated cells was 36.6% lower than in control non-pre-treated cells (p = 0.0128), whereas EV-TNF-α pre-treatment resulted in activity 11.7% higher than in control non-pre-treated cells and 76.3% higher than in EV-pre-treated cells (p = 0.0009). This enhanced response persisted at 96 h, with phagocytic activity remaining 77.7% and 32.2% higher than in control non-pre-treated and EV-pre-treated cells, respectively (p = 0.0002 and p = 0.0470, respectively).

**Figure 6.**
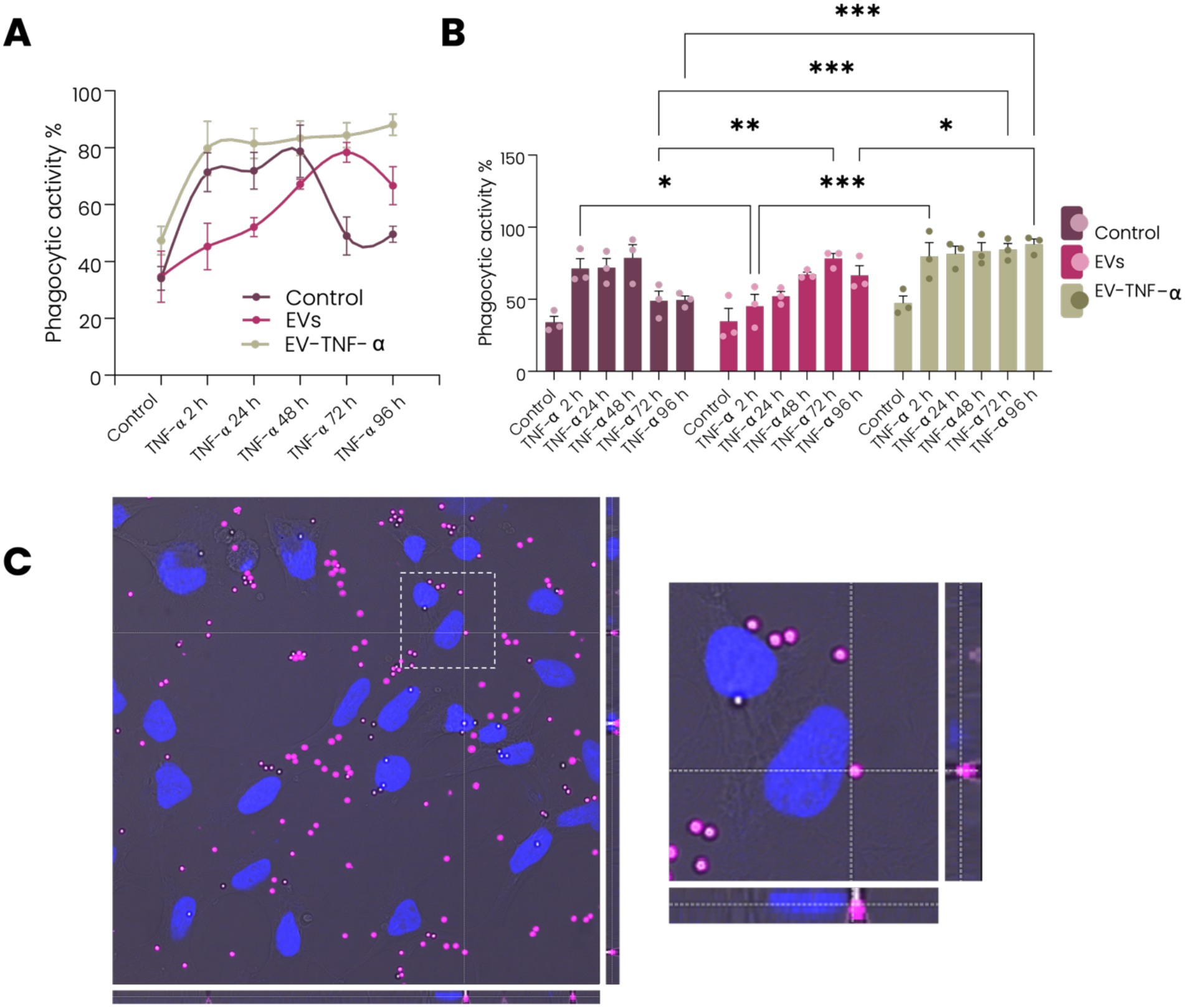
EVs induce long-term reprogramming of TNF-α-induced phagocytic response in human microglia. Microglial cells were pre-treated for 96 h with 1 AU of EVs derived from unstimulated microglia (EVs) or TNF-α-activated microglia (EV-TNF-α), followed by secondary stimulation with 20 ng/mL TNF-α for the indicated durations. (**A**) Changes in phagocytic activity following TNF-α stimulation in control cells without EV pre-treatment and in cells pre-treated with EVs or EV-TNF-α. Solid lines represent LOWESS-smoothed curves. (**B**) Quantification of phagocytic activity at the indicated time points. Data are presented as mean ± SEM from three independent biological experiments (n = 3). Statistical significance was determined using two-way ANOVA followed by Tukey’s multiple-comparisons test. *p < 0.05, **p < 0.01, ***p < 0.001. (**C**) A representative digital image of a randomly selected field acquired with a confocal microscope (Leica SP8, Leica Microsystems). Internalisation of phagocytosed material was verified by using Z stacks acquired through confocal microscopy. EVs, extracellular vesicles; EV-TNF-α, extracellular vesicles derived from TNF-α-activated microglial cells; SEM, standard error of the mean; TNF-α, tumour necrosis factor alpha.

We next investigated the effects of EV training on IFN-γ-induced microglial phagocytic activity (Figure 7 A,B). Control cells without EV pre-treatment responded to IFN-γ with a rapid rise in phagocytic activity at 2 h, followed by a partial decline and return towards baseline by 96 h. Pre-treatment with EVs from unstimulated microglia resulted in a slower but progressive increase that reached its maximum at 72-96 h and remained elevated at the end of the observation period (by 54.6% compared with control cells (p = 0.0018)). EV-IFN-γ-pre-treated cells showed markedly elevated basal phagocytic activity relative to control cells without pre-treatment (by 76%, p = 0.0235), and their response to IFN-γ developed gradually, peaking at 72 h and remaining high at 96 h, with phagocytic activity 41.3% higher than in non-pre-treated cells at the same time point (p = 0.0204).

**Figure 7.**
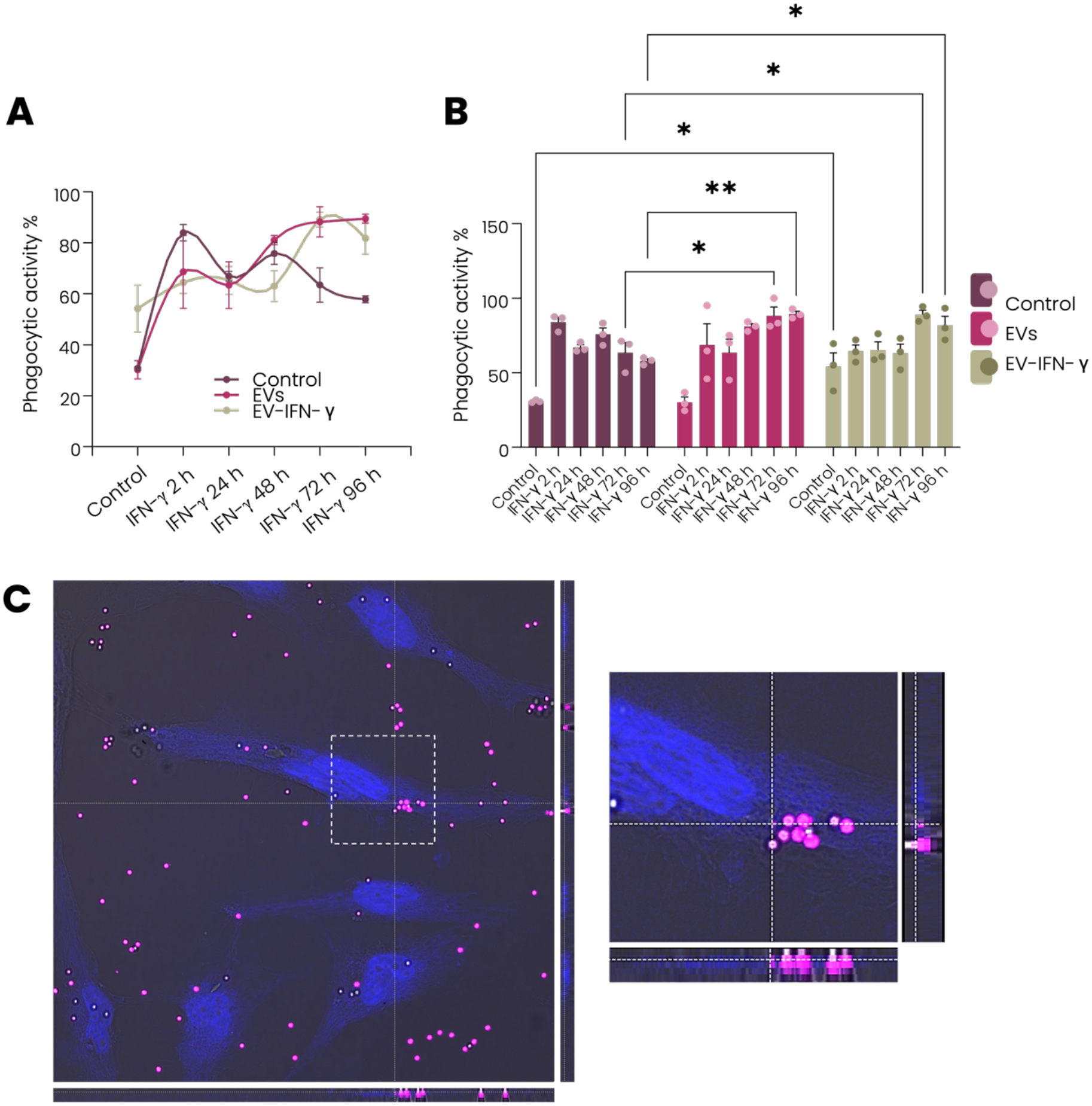
EVs induce long-term reprogramming of IFN-γ -induced phagocytic response in human microglia. Microglial cells were pre-treated for 96 h with 1 AU of EVs derived from unstimulated microglia (EVs) or IFN-γ-activated microglia (EV-IFN-γ), followed by secondary stimulation with 20 ng/mL IFN-γ for the indicated durations. (**A**) Dynamics of phagocytic activity following IFN-γ stimulation in cells without EV pre-treatment and in cells pre-treated with EVs or EV-IFN-γ. Solid lines represent LOWESS-smoothed curves. (**B**) Quantification of phagocytic activity at the indicated time points. Data are presented as mean ± SEM from three independent biological experiments (n = 3). Statistical significance was determined using two-way ANOVA followed by Tukey’s multiple-comparisons test. *p < 0.05, **p < 0.01. (**C**) A representative digital image of a randomly selected field acquired with a confocal microscope (Leica SP8, Leica Microsystems). Internalisation of phagocytosed material was verified using Z-stacks acquired through confocal microscopy. EVs, extracellular vesicles; EV-IFN-γ, extracellular vesicles derived from IFN-γ-activated microglial cells; IFN-γ, interferon gamma; SEM, standard error of the mean.

Our findings indicate that EV training establishes a long-term reprogramming of microglial phagocytic responses to TNF-α and IFN-γ.

### 3.5. EV exposure modulates the timing and magnitude of IL-6 secretion in TNF-α- and IFN-γ-stimulated microglia

To determine whether EV-induced changes in the microglial immune phenotype were also reflected in cytokine secretion, IL-6 levels in the culture medium were quantified following secondary stimulation with TNF-α or IFN-γ. After exposure to TNF-α, IL-6 secretion increased progressively over time in all experimental groups (Figure 8 A,B). At 24 h, IL-6 levels were comparable between control cells without EV pre-treatment and cells pre-treated with either EVs or EV-TNF-α. A further increase was observed at 48 h, whereas the largest differences between the groups became apparent at 72 h. At this time point, the greatest differences between groups were observed, with EV-TNF-α-pre-treated cells showing the highest IL-6 secretion, reaching levels 73.2% higher than in cells without EV pre-treatment (p = 0.0100) and 52.7% higher than in cells pre-treated with control EVs (p = 0.0382) (Figure 8 A,B).

**Figure 8.**
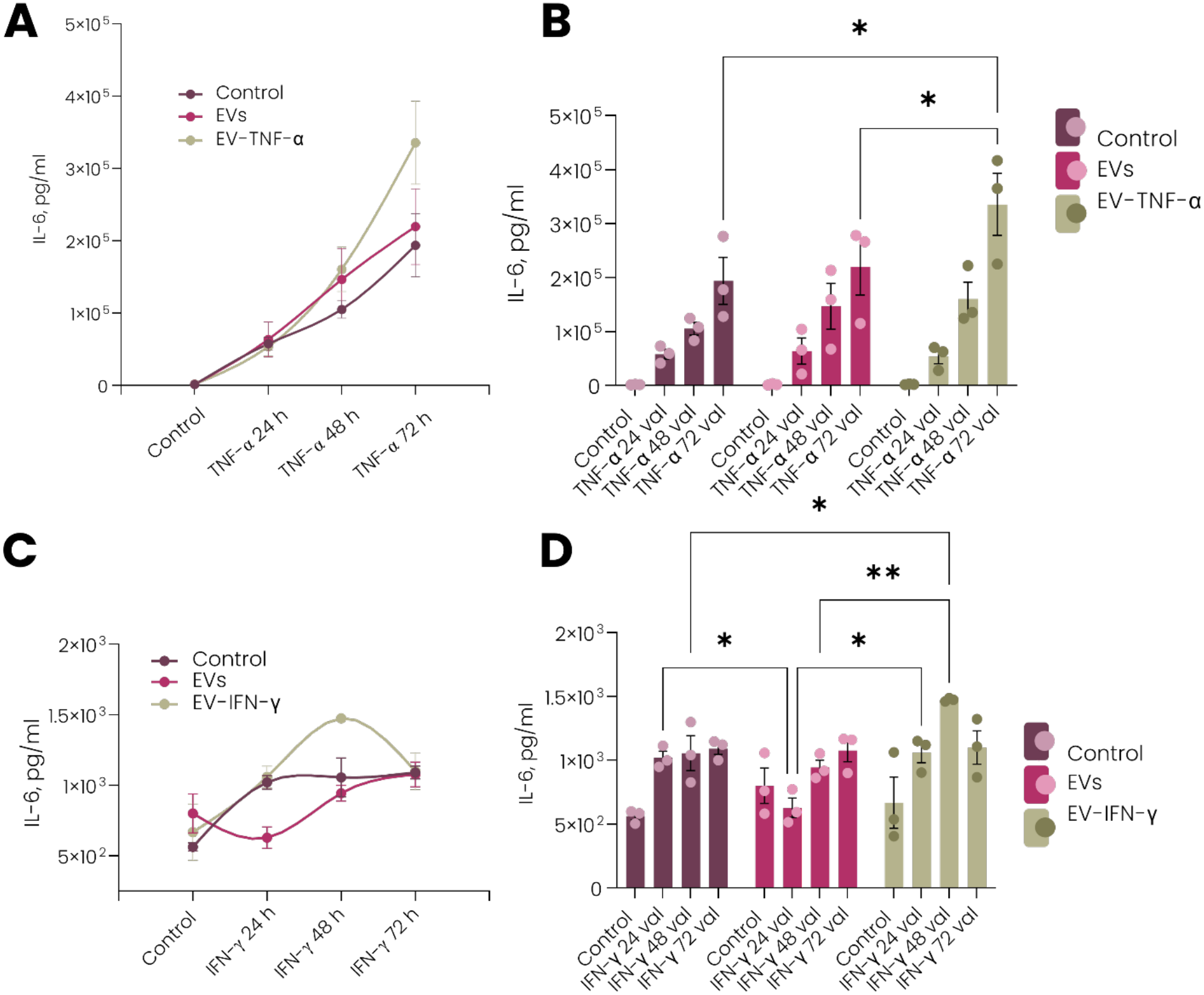
EVs induce long-lasting changes in the temporal regulation of IL-6 secretion in microglia stimulated with TNF-α and IFN-γ. Microglial cells were pre-treated for 96 h with EVs derived from unstimulated microglia (EVs), TNF-α-activated microglia (EV-TNF-α), or IFN-γ-activated microglia (EV-IFN-γ), followed by secondary stimulation with 20 ng/mL TNF-α or IFN-γ for the indicated durations. (**A**) Dynamics of IL-6 secretion following secondary TNF-α stimulation. Solid lines represent LOWESS-smoothed curves. (**B**) Quantification of IL-6 concentrations in the culture medium at the indicated time points. (**C**) Dynamics of IL-6 secretion following secondary IFN-γ stimulation. Solid lines represent LOWESS-smoothed curves. (**D**) Quantification of IL-6 concentrations in the culture medium at the indicated time points. Data are presented as mean ± SEM from three independent biological experiments (n = 3). Statistical significance was determined using two-way ANOVA followed by Tukey’s multiple-comparisons test. *p < 0.05, **p < 0.01. EVs, extracellular vesicles; EV-TNF-α, extracellular vesicles derived from TNF-α-activated microglial cells; EV-IFN-γ, extracellular vesicles derived from IFN-γ-activated microglial cells; IFN-γ, interferon gamma; IL-6, interleukin-6; SEM, standard error of the mean; TNF-α, tumour necrosis factor alpha.

IFN-γ induced a different pattern of IL-6 secretion in microglia (Figure 8 C, D). Control cells without EV pre-treatment and cells pre-treated with EVs from unstimulated microglia secreted comparable amounts of IL-6 by 72 h. In contrast, EV-IFN-γ-pre-treated cells exhibited a transient peak in IL-6 secretion at 48 h, with levels 39.6% higher than in control cells without EV pre-treatment (p = 0.0200) and 56.2% higher than in cells pre-treated with EVs (p = 0.0031) at the same time point. By 72 h, IL-6 concentrations had reached similar levels across all three groups.

Our results show that both pro-inflammatory cytokines induced different temporal patterns of IL-6 secretion: in TNF-α-treated cells, differences between groups became more pronounced over time, whereas after exposure to IFN-γ, they were most evident at an intermediate time point. Notably, although absolute IL-6 concentrations differed by more than two orders of magnitude between the TNF-α and IFN-γ groups, the relative effect of EV pre-conditioning at the respective peak time points was of comparable magnitude (1.7-fold for EV-TNF-α at 72 h and 1.4-fold for EV-IFN-γ at 48 h, each relative to cells without EV pre-treatment).

Taken together, our findings demonstrate that microglial EVs induce long-term changes in lipid raft formation, phagocytic activity, and IL-6 secretion dynamics following subsequent TNF-α and IFN-γ stimulation, with the nature of these changes shaped by the activation state of the EV-secreting microglia. EVs released by unstimulated microglia primarily delayed and prolonged the responses, whereas EVs from activated microglia elicited earlier, stronger, and more sustained responses.

### 3.6. The activation state of EV-secreting microglia determines EV-mediated modulation of H3K27ac enrichment at the IL6 promoter

H3K27ac enrichment at the *IL6* promoter was assessed by ChIP-qPCR following EV pretreatment and subsequent inflammatory stimulation with TNF-α or IFN-γ (Figure 9 A, B). Data are presented as relative enrichment, with untreated control cells set to 1.0. Under basal conditions, pretreatment with EVs derived from unstimulated microglia reduced H3K27ac enrichment by 48% compared with control cells (p = 0.0157). In contrast, pretreatment with EVs derived from TNF-α-activated microglia resulted in a 112% increase in H3K27ac enrichment compared with unstimulated EV-pretreated cells (p = 0.0498).

**Figure 9.**
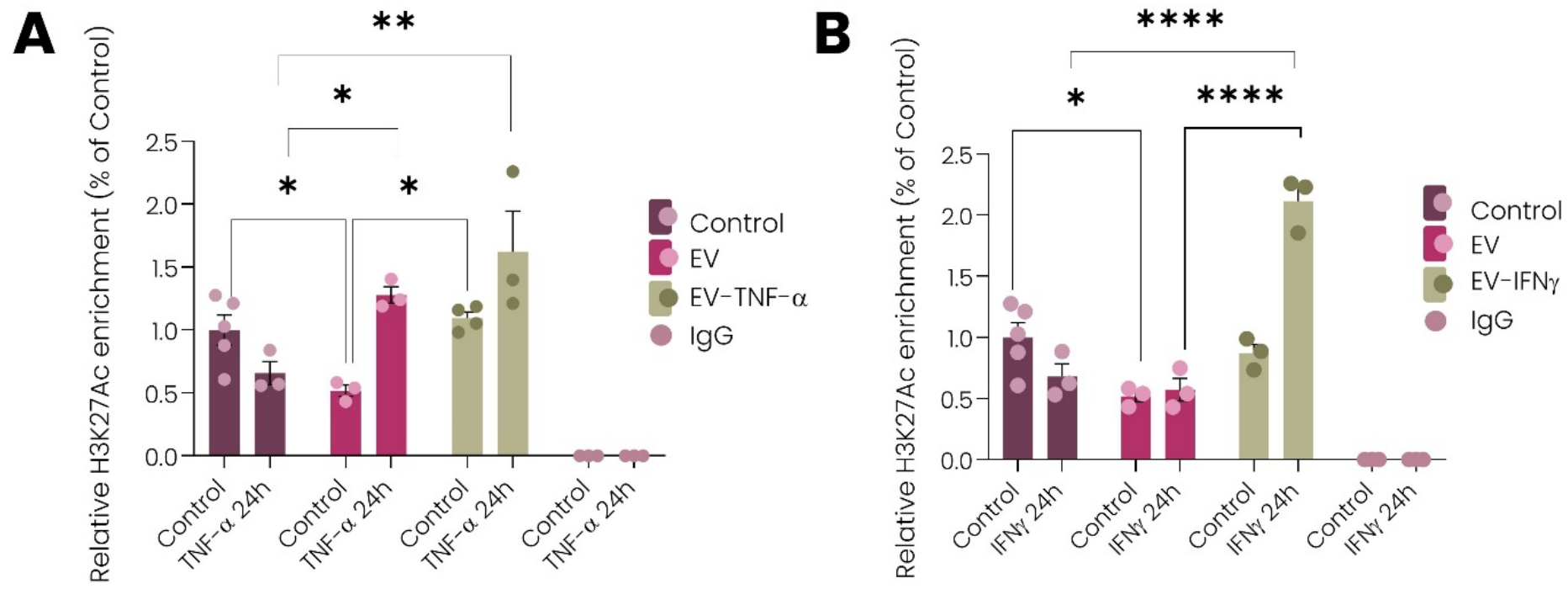
Effects of microglia-derived extracellular vesicles on H3K27ac enrichment at the IL6 promoter. (**A**) H3K27ac enrichment in recipient cells following treatment with EVs derived from control or TNF-α-activated microglia and subsequent 24 h TNF-α stimulation. (**B**) H3K27ac enrichment following treatment with EVs derived from control or IFN-γ-activated microglia and subsequent 24 h IFN-γ stimulation. H3K27ac enrichment was assessed by ChIP-qPCR and expressed as a percentage of input DNA (% input). IgG served as a negative control (signal undetectable). Data are presented as mean ± SEM (n = 3 independent biological replicates). Statistical significance: *p < 0.05, **p < 0.01, ****p < 0.0001.

Following 24 h TNF-α stimulation, H3K27ac enrichment in cells pretreated with EVs derived from unstimulated microglia increased by 94% compared with TNF-α-stimulated control cells (p= 0.0478). Similarly, cells pretreated with EVs derived from TNF-α-activated microglia exhibited a 145% increase compared with TNF-α-stimulated control cells (p = 0.0021). Furthermore, H3K27ac enrichment in cells pretreated with EVs derived from TNF-α-activated microglia followed by TNF-α stimulation was 27% higher than in cells pretreated with EVs derived from unstimulated microglia followed by TNF-α stimulation; however, this difference was not statistically significant (p > 0.05).

Next, H3K27ac enrichment at the *IL6* promoter was assessed following 24 h of IFN-γ stimulation (Figure 9 B). Pretreatment with unstimulated EVs reduced H3K27ac enrichment by approximately 48% compared with untreated control cells (p = 0.0310).

Following 24 h of IFN-γ stimulation, pretreatment with unstimulated EVs resulted in an approximately 16% reduction in H3K27ac enrichment compared with IFN-γ-stimulated control cells, although this difference was not statistically significant (p > 0.05). In contrast, pretreatment with EV-IFN-γ markedly increased H3K27ac enrichment by approximately 211% compared with IFN-γ-stimulated control cells (p < 0.0001). Furthermore, H3K27ac enrichment in cells pretreated with EV-IFN-γ was approximately 269% higher than in cells pretreated with unstimulated EVs following IFN-γ stimulation (p < 0.0001).

No detectable H3K27ac enrichment was observed in IgG-negative controls.

### 3.7. EV-mediated modulation of H3K4me1 enrichment at the *IL6*-associated enhancer region depends on the activation state of EV-secreting microglia

We next investigated H3K4me1 enrichment at the IL6-associated enhancer following EV pretreatment and subsequent TNF-α stimulation (Figure 10 A). Interestingly, TNF-α stimulation markedly increased H3K4me1 enrichment in both EV-pretreated groups. Compared with TNF-α-stimulated control cells, enrichment was 131% higher following pretreatment with unstimulated EVs and 174% higher following pretreatment with EV-TNF-α (p = 0.0411).

**Figure 10.**
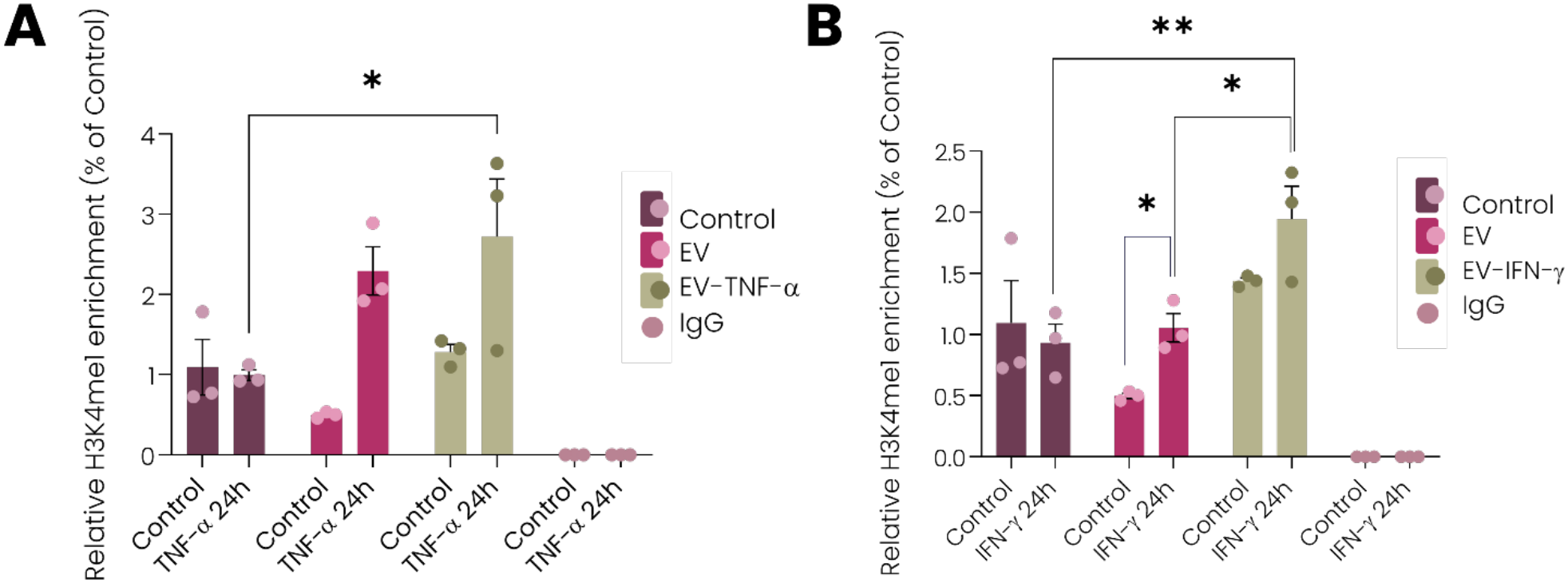
Effects of microglia-derived extracellular vesicles on H3K4me1 enrichment at the IL6 enhancer. (**A**) H3K4me1 enrichment at the *IL6*-associated enhancer region following pretreatment with unstimulated EVs or EVs derived from TNF-α-stimulated microglia (EV-TNF-α), followed by 24 h TNF-α stimulation. (**B**) H3K4me1 enrichment at the *IL6*-associated enhancer region following pretreatment with unstimulated EVs or EVs derived from IFN-γ-stimulated microglia (EV-IFN-γ), followed by 24 h IFN-γ stimulation. ChIP-qPCR enrichment was calculated as a percentage of input DNA (% input) and subsequently normalised to the untreated control group (set to 1.0). IgG served as a negative control (signal undetectable). Data are presented as mean ± SEM (n = 3 independent biological replicates). Statistical significance: *p < 0.05, **p < 0.01

A similar analysis was performed following IFN-γ stimulation (Figure 10 B). After 24 h of IFN-γ exposure, H3K4me1 enrichment in the EV-pretreated group increased by approximately 112% relative to its corresponding basal condition (p = 0.0187). Notably, combined EV-IFN-γ pretreatment and subsequent IFN-γ stimulation resulted in the highest H3K4me1 enrichment, exceeding that in IFN-γ-stimulated control cells by approximately 109% (p = 0.0084) and that in cells pretreated with unstimulated EVs by 84% (p = 0.0136).

Collectively, these findings demonstrate that microglia-derived EVs modulate H3K27ac and H3K4me1 enrichment at the IL6 promoter and enhancer in a manner dependent on the activation state of the EV-secreting cells. Notably, EVs from inflammatory-activated microglia establish a distinct basal epigenetic state and potentiate H3K27ac and H3K4me1 enrichment upon subsequent inflammatory stimulation. This suggests that EV-mediated epigenetic priming may contribute to the establishment of inflammatory memory in recipient microglia.

## 4. Discussion

Microglial priming has been recognised for decades as a process in which prior exposure to inflammatory stimuli alters responses to subsequent challenges [32]. Currently, this phenomenon is increasingly being viewed within the broader framework of TRIM [22, 33]. However, the role of EVs in inducing microglial priming and TRIM remains largely unexplored. Here, we hypothesised that EVs induce TRIM in human microglia and tested this hypothesis using a simplified *in vitro* model of EV-mediated microglial communication. Our results show that EVs induce long-term functional reprogramming of human microglia, altering their responses to subsequent stimuli - a phenomenon known as TRIM. We also show that the TRIM response is determined by the activation state of EV-secreting microglia, as equivalent amounts of EVs from the same cells, either stimulated or unstimulated with different pro-inflammatory factors, induced distinct TRIM responses in recipient cells.

As readouts of EV-induced long-term functional reprogramming in microglia, we selected lipid raft formation, phagocytic activity and IL-6 secretion.

Lipid rafts represent highly dynamic plasma membrane microdomains enriched in cholesterol, sphingolipids, and signalling proteins [34]. Different stimuli, such as Toll-like receptor (TLR) ligands, induce coalescence of small nanoscale lipid rafts into larger, more stable structures that can be visualised and quantified by conventional confocal microscopy with fluorescent cholera toxin subunit B conjugates [31, 35]. These enlarged and relatively stable lipid raft structures serve as organising platforms and signalling hubs for receptors and proteins involved in inflammatory responses and are often referred to as inflammarafts [35, 36]. Several reports demonstrated the role of inflammarafts in microglia-driven neuroinflammation [37, 38] and macrophage-mediated chronic inflammation in atherosclerosis [36, 39]. We have demonstrated previously that EVs act as potent inducers of lipid raft formation in human microglia through TLR4, αVβ3/αVβ5 integrin and P2X4R signalling pathways [29, 31]. The disruption of lipid rafts with the cholesterol-removing agent methyl-β-cyclodextrin prevented EV-induced downstream events such as phagocytic activation and autophagy in microglia [29]. As mentioned above, inflammarafts may contribute to the development of TRIM [27, 40]. In the present study, we investigated how EVs affect long-term reprogramming of lipid raft formation in human microglia. Strikingly, secondary TNF-α and IFN-γ stimulation induced faster, stronger, and more sustained lipid raft formation in cells pretreated with EV-TNF-α or EV-IFN-γ, whereas EVs from unstimulated microglia elicited delayed responses. These findings provide the first evidence that EVs induce long-term reprogramming of lipid raft formation, dependent on the activation state of the EV-secreting cells. How EVs induce long-term reprogramming of lipid raft formation remains to be elucidated in future studies. TRIM is associated with metabolic and epigenetic reprogramming, including epigenetic modifications of genes involved in lipid raft regulation [17, 27, 41]. In addition, TRIM is associated with upregulation of cholesterol and fatty acid biosynthesis pathways [41]. Notably, mevalonate, an intermediate of the cholesterol biosynthesis pathway, is essential for myeloid cell training in response to β-glucan and oxLDL, whereas statins, which inhibit mevalonate production, prevent TRIM induction [42]. In this context, of particular interest is our finding that EVs induce long-term changes in the expression of microglial cholesterol 25-hydroxylase (CH25H), which depend on the activation state of the EV-secreting cells. CH25H catalyses the conversion of cholesterol into 25-hydroxycholesterol (25-HC), a regulator of cholesterol turnover and innate immune responses [43, 44]. 25-HC acts as an effector of type I interferon-mediated antiviral responses and an amplifier of inflammatory signalling [44]. Interestingly, it can also induce the reorganisation of distinct cholesterol pools within the plasma membrane [45]. In our experimental setting, pretreatment with EVs from unstimulated microglia resulted in markedly lower basal CH25H expression compared with control and EV-IFN-γ-pretreated cells. Conversely, EV-TNF-α pretreatment increased CH25H expression at 48, 72 and 96 h following secondary TNF-α stimulation. We therefore propose that EV-induced long-term reprogramming of CH25H expression may contribute to the distinct functional responses of microglia observed in this study. Many other mechanisms may be involved and act simultaneously. For example, it has been proposed that ATP-binding cassette transporter A1 (ABCA1), which promotes cholesterol efflux from the plasma membrane, can be modulated epigenetically and/or at the post-transcriptional level to promote lipid raft formation during HIV induced TRIM [27]. It is also important to note that lipid raft signalling represents an upstream event that initiates and modulates multiple downstream processes, including phagocytosis, autophagy, and chronic inflammatory responses [29, 38]. We therefore propose that long-term reprogramming of lipid raft formation may represent a broader, potentially universal mechanism governing diverse downstream responses in recipient cells (Fig. 11).

**Figure 11.**
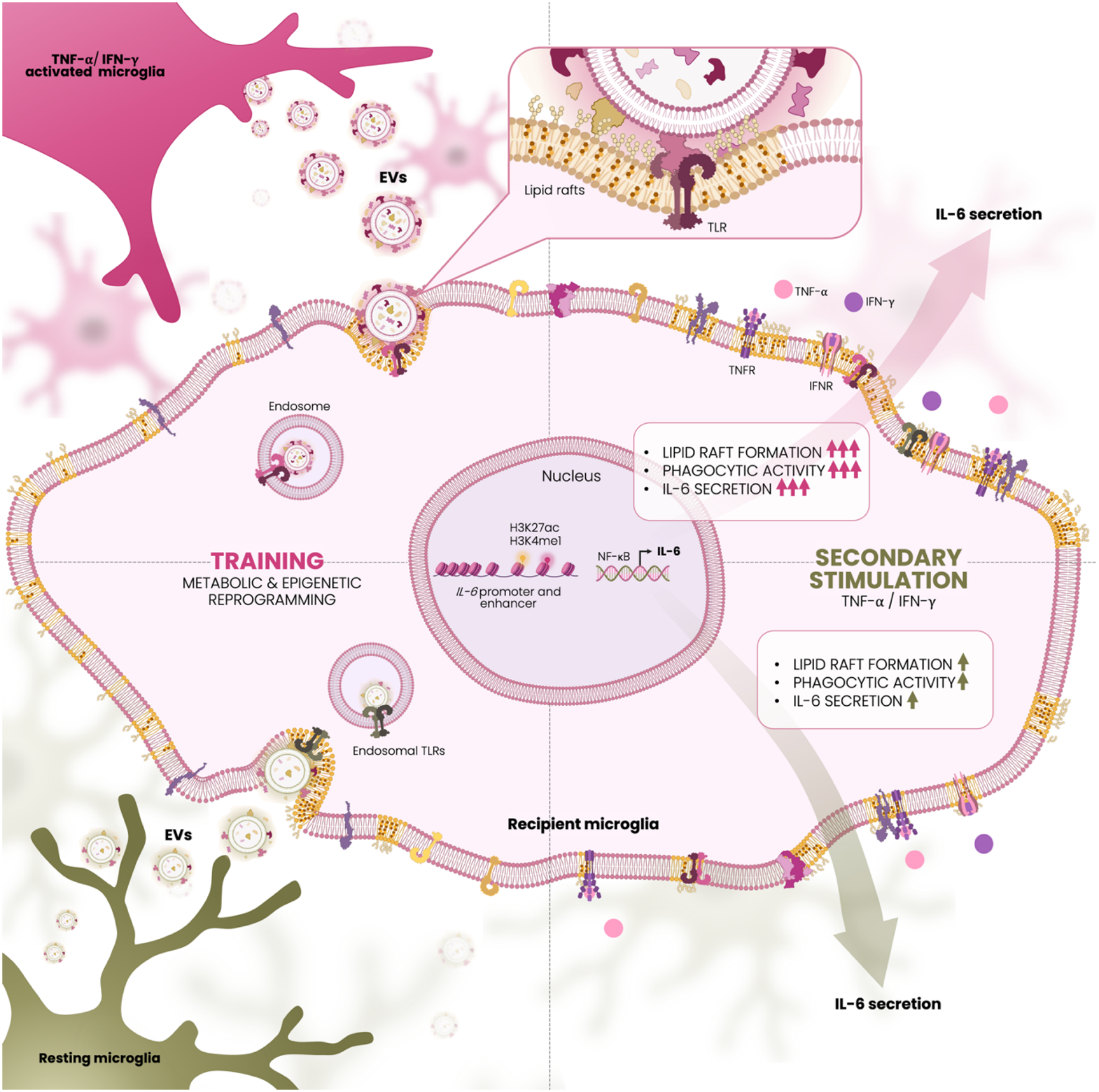
Conceptual model of EV-induced trained immunity in microglia. EVs, extracellular vesicles; IFN-γ, interferon gamma; IFNR, interferon gamma receptor; IL-6, interleukin-6; NF-κB, nuclear factor kappa B; TLR, Toll-like receptor; TNF-α, tumour necrosis factor alpha; TNFR, tumour necrosis factor receptor; TRIM, trained immunity.

Microglial phagocytic activity is dynamically regulated as part of innate immune memory, encompassing both TRIM and immune tolerance, which are driven by metabolic and epigenetic reprogramming [46, 47]. High-dose LPS priming has been shown to increase microglial phagocytic activity both *in vitro* and *in vivo* [48]. Similarly, a single LPS challenge induced prolonged suppression of the pro-inflammatory response to subsequent LPS stimulation, accompanied by enhanced phagocytic activity [49]. We have previously demonstrated that EVs enhance phagocytic activity in human microglia [31]. Here, we extend these findings by demonstrating that EVs induce long-term reprogramming of microglial phagocytic responses to subsequent TNF-α or IFN-γ stimulation. Pretreatment with EV-TNF-α or EV-IFN-γ markedly increased basal phagocytic activity and promoted sustained phagocytic responses to the secondary stimuli, whereas EVs from unstimulated microglia had no such pronounced effects.

Epigenetic reprogramming is a key mechanism underlying TRIM, enabling development of altered transcriptional responses to subsequent inflammatory challenges [17, 22]. In particular, H3K27ac is associated with active promoters and enhancers, whereas H3K4me1 is a hallmark of enhancer regions and is implicated in enhancer priming [23, 50]. Here we demonstrate that microglial EVs modulate H3K27ac and H3K4me1 enrichment at the IL6 promoter and enhancer in a manner dependent on the activation state of the EV-secreting cells. These findings demonstrate that EV-mediated epigenetic priming contributes to the establishment of inflammatory memory and the subsequent modulation of inflammatory responses of microglia.

Thus, here we demonstrate that EVs induce epigenetic and functional reprogramming of human microglia which lasts for at least one week and depends on the activation state of EV-secreting cells. It should be noted that secondary stimulation in our experimental design used the same pro-inflammatory stimulus as that initially applied to EV-secreting microglia. Thus, we could not directly compare the effects of EVs derived from microglia activated by different stimuli. Future studies should compare the responses of microglia pretreated with EV-TNF-α or EV-IFN-γ to a common secondary TNF-α challenge to determine whether EV-induced TRIM is stimulus-specific. Our findings raise the question about the mechanisms regulating EV-induced TRIM response in microglia. It is well known that most of the TRIM agonists act through the pattern recognition receptors (PRRs), which are predominantly expressed by innate immune cells [17, 18, 22]. PRRs recognise pathogen-associated molecular patterns (PAMPs) such as LPS, β-glucan and damage associated molecular patterns (DAMPs)-HSP70, HMGB1 proteins, S100, oxidised LDL, vimentin, fibronectin, and others-which are released during sterile tissue injury [51]. TLRs represent the best-characterised PRR family, sensing PAMPs and DAMPs to initiate and shape cellular responses to environmental cues, thereby regulating immune and inflammatory processes [51]. Growing evidence indicates the involvement of both cell-surface and endosomal TLRs in EV-mediated intercellular communication [40]. EVs can modulate TLR signalling through direct delivery of TLR ligands on their surface and/or by transferring TLRs and/or adaptor proteins to recipient cells [29, 40, 52]. We hypothesise that EVs induce TRIM by targeting and reprogramming TLR signalling networks in recipient cells (Fig. 11). We further propose that, upon injury or inflammatory activation, cells release DAMP-carrying EVs that engage TLRs on recipient cells and induce TRIM to prime tissues for subsequent inflammatory challenges. EV-mediated engagement and modulation of TLR signalling in resting (unprimed) cells may thus provide an initiating signal for TRIM, enabling rapid priming of neighbouring tissues against subsequent insults. Furthermore, the ability of EVs to act over long distances may extend this reprogramming to hematopoietic and other tissue-resident stem cells to induce central TRIM. Similarly, EVs secreted from unstimulated cells could reprogram surrounding tissues to the “healthy”, or “normal” state. Further studies, particularly in animal models lacking specific TLR signalling components, are needed to validate these hypotheses.

Last but not least, our findings that EVs can induce TRIM have important implications for understanding the therapeutic mechanisms of EV-based interventions. Beyond their direct effects on recipient cells, EVs may exert therapeutic benefits by reprogramming cellular responses to subsequent inflammatory challenges. Harnessing this capacity could open new avenues for developing EV-based therapeutic strategies tailored to specific disease conditions, either by enhancing protective TRIM responses or suppressing maladaptive and sustained inflammation.

## Acknowledgements

The authors gratefully acknowledge Dr. E. Šimoliūnas from the Life Sciences Center (Vilnius, Lithuania) for assistance with extracellular vesicle characterisation using NTA.

## Data Availability Statement

All data associated with this study are present within the main text or the supplementary materials.

## Declaration of Generative AI and AI-Assisted Technologies in the Writing Process

During the preparation of this manuscript, the authors used ChatGPT (OpenAI) to assist with language editing, including grammar, readability, and overall clarity. All AI-assisted suggestions were critically reviewed and revised as necessary by the authors. The authors take full responsibility for the scientific content of this manuscript.

