## Supplementary material (Appendices 1-4) for "The activation state of EV-secreting cells determines their capacity to induce trained immunity in recipient microglia"

### Supplemental material

**Appendix 1.** Primary antibodies used for Western blot analysis

| Target protein | Host / clonality | Manufacturer | Catalogue No. | Dilution |
| --- | --- | --- | --- | --- |
| CD81 | Rabbit monoclonal (clone D3N2D) | Cell Signaling Technology | 56039 | 1:1000 |
| CD9 | Rabbit monoclonal (clone D8O1A) | Cell Signaling Technology | 13174 | 1:1000 |
| Syntenin-1 | Mouse monoclonal (S-31) | Santa Cruz Biotechnology | sc-100336 | 1:200 |
| PARP1 | Rabbit polyclonal | Santa Cruz Biotechnology | sc-7150 | 1:200 |
| MFG-E8 | Mouse monoclonal (F-5) | Santa Cruz Biotechnology | sc-271574 | 1:200 |
| MHC-I | Mouse monoclonal (F-3) | Santa Cruz Biotechnology | sc-55582 | 1:800 |
| TNF-α | Rabbit monoclonal (D1G2) | Cell Signaling Technology | 8184 | 1:1000 |
| CH25H | Mouse monoclonal (1G8) | Sigma-Aldrich | SAB1403010 | 2 µg/mL |
| β-Actin | Rabbit monoclonal (D6A8) | Cell Signaling Technology | 8457 | 1:1000 |

**Appendix 2.** Genomic regions and primer sequences used for ChIP-qPCR analysis

| Gene | Primer Sequences (5′ → 3′) |
| --- | --- |
| *IL-6* (promoter) | F: TTCGGTCCAGTTGCCTTCTC<br>R: TCTTCTCCTGGGGGTACTGG |
| *IL-6* (enhancer) | F: CTCAGCCTCTGCCTTGATCC<br>R: GAGTTAGGATGTGCGCAGGA |

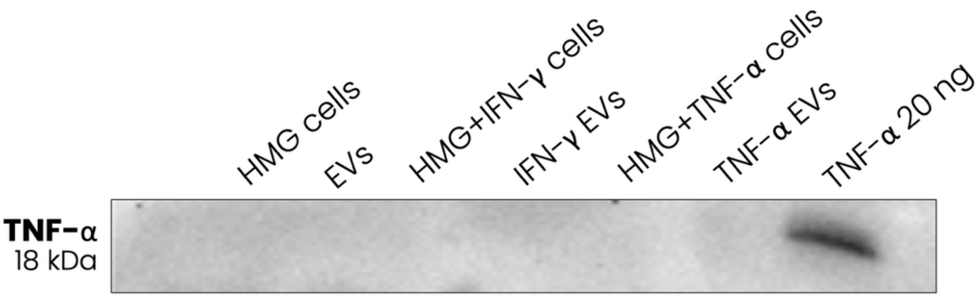


**Appendix 3.** Western blot analysis of TNF-α in microglia-derived EV preparations. Representative Western blot showing TNF-α detection in EV preparations and cell lysates from unstimulated, IFN-γ-stimulated, and TNF-α-stimulated microglia. Recombinant human TNF-α (20 ng) was included as a positive control. No detectable TNF-α signal was observed in the EV preparations or cell lysates.

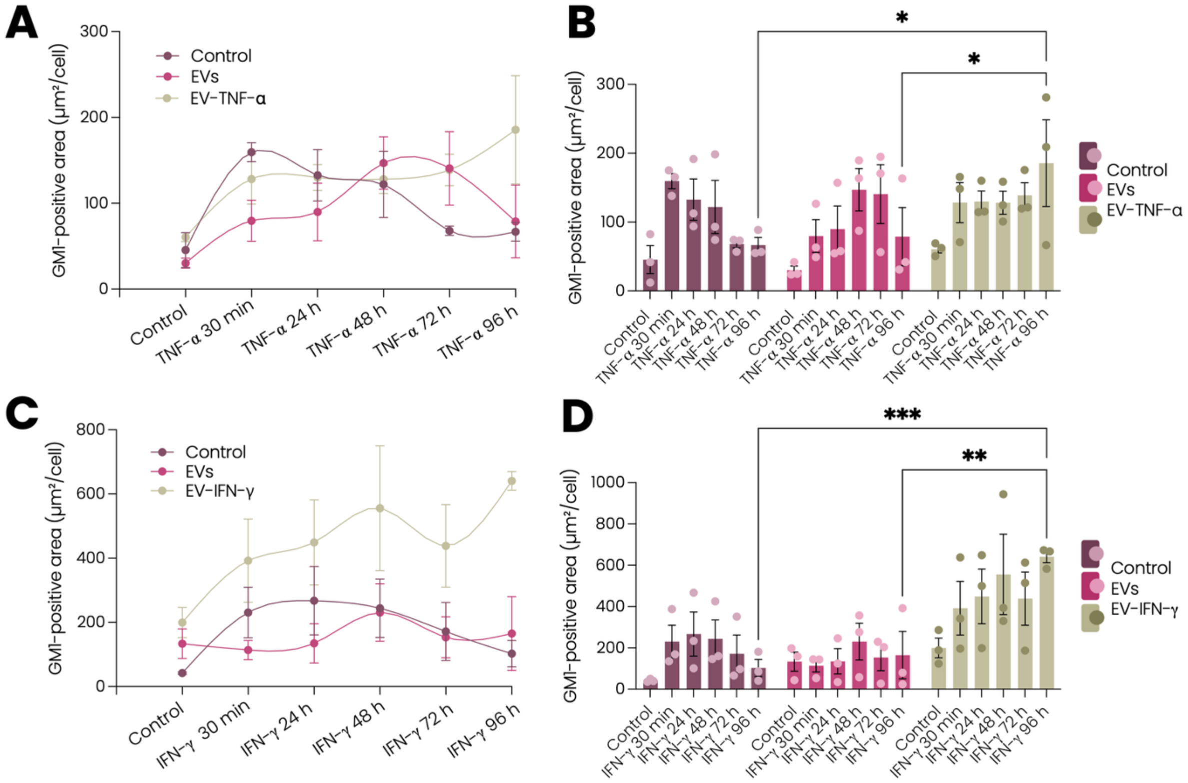


**Appendix 4.** Effects of EV pre-treatment on the GM1-positive area in human microglia following TNF-α and IFN-γ stimulation. Cells were pre-treated with 1 AU of EVs for 96 h and subsequently stimulated with 20 ng/mL TNF-α or IFN-γ for the indicated durations. (**A**, **C**) Dynamics of changes in the GM1-positive area per cell following TNF-α (**A**) or IFN-γ (**C**) stimulation in cells without EV pre-treatment and in cells pre-treated with EVs derived from

unstimulated or cytokine-activated microglia. Solid lines represent LOWESS-smoothed curves. (**B**, **D**) Quantification of the GM1-positive area per cell ($\mu m^2$/cell) at the indicated time points following TNF-α (**B**) or IFN-γ (**D**) stimulation. Data are presented as mean ± SEM from three independent biological experiments ($n = 3$). Statistical significance was determined using two-way ANOVA followed by Tukey’s multiple-comparisons test. $*p < 0.05$, $**p < 0.01$, $***p < 0.001$. EVs, extracellular vesicles; EV-TNF-α, extracellular vesicles derived from TNF-α-activated microglial cells; EV-IFN-γ, extracellular vesicles derived from IFN-γ-activated microglial cells; GM1, monosialotetrahexosylganglioside; TNF-α, tumour necrosis factor alpha; IFN-γ, interferon gamma; SEM, standard error of the mean.
